# 1.94 Å sheep scrapie structure suggests conformational etiology for prion transmission barriers

**DOI:** 10.64898/2026.12.16.774010

**Authors:** Jakub Soukup, Efrosini Artikis, Parvez Alam, Forrest Hoyt, Andrew G. Hughson, Cindi L. Schwartz, Suzette A. Priola, David A. Schneider, Byron Caughey

## Abstract

Scrapie, a naturally occurring, fatal prion disease that impacts sheep and goats, is the prototypical prion disease, with the prion hypothesis largely established based on sheep scrapie and the rodent-adapted prion strains isolated from it. However, the structure(s) of infectious sheep prion fibrils and the motifs associated with their transmissibility have yet to be elucidated. Here, we present a 1.94 Å-resolution cryo-electron microscopy structure of prion fibrils isolated from susceptible sheep, the first prion structure from naturally infected domestic livestock. This high-resolution structure has both similarities and differences to those previously determined for deer and rodent prions and identifies water molecules coordinating with fibril residues in a manner that may be important for resistance to prion infection.

## Main Text

Prion diseases are fatal neurodegenerative disorders that affect a wide range of mammalian species, including humans (*1, 2*). These disorders are caused by the misfolding and aggregation of the host-encoded cellular prion protein (PrP^C^) into a β-sheet-rich, self-replicating isoform, PrP^Sc^, that is the primary component of the infectious prion (*3*). Prions cause scrapie in sheep and goats and is the earliest recognized, and one of the most extensively studied, naturally occurring prion infections. Depending on the amino acid sequence of PrP^C^, there are sheep that have PrP genotypes (*PRNP*) that are susceptible (A_136_R_154_Q_171_, ARQ) or resistant (A_136_R_154_R_171_, ARR) to classical sheep scrapie. Although transmission of scrapie prions to humans has not been documented, continued surveillance is needed in part because scrapie can not only be caused by exogenous infections with classical scrapie prions, but can also arise sporadically in sheep, giving rise to ‘atypical’ sheep prions that might alter interspecies transmission potentials (*4*), including to other livestock species such as cattle (*5*). Despite scrapie’s historical significance and prevalence, there is no high-resolution structure of the sheep scrapie prion. This has impeded efforts to fully understand the molecular basis of its relative transmissibility, notably how variations in prion structure (i.e., prion strain diversity) might alter scrapie’s pathogenicity, potentially impacting human health both directly and indirectly via infection of livestock species, such as cattle, in the human food supply. Importantly, detailed prion structures can also provide rational foundations for vaccine and therapeutic developments (*6–8*).

We and others have recently solved cryo-electron microscopy (cryo-EM)-based structures of fully infectious brain-derived PrP^Sc^ prion strains from hamsters (*9*), mice (*3, 10–12*), and deer (*13*). These structures have begun to define precisely how PrP^Sc^ fibrils can differ from their PrP^C^ precursors. Specifically, these PrP^Sc^ isolates are amyloid fibrils with parallel-in-register β-sheet (PIRIBS) cores (*14*), whereas PrP^C^ is monomeric, with predominant disordered and α-helical domains. Each PrP^Sc^ prion strain has a distinct core conformation, providing a unique template on the fibril ends where seeded polymerization (i.e., fibril elongation) occurs to drive faithful propagation of a given strain conformer and phenotype. All rodent prion structures were derived from prions that originated in scrapie-infected sheep, and were isolated by multiple serial passages into different rodent species (*15*). However, sheep and rodents differ in their PrP^C^ amino acid sequences, likely enabling conformational changes during the sheep-to-rodent adaptation process that altered prion transmissibility and allowed for infection of mice and hamsters. In this study, we aimed to solve a sheep scrapie structure and consider its mechanistic implications for its transmissibility, or lack thereof, to humans, rodents, and sheep with different *PRNP* genotypes (*16*).

### Sheep PrP^Sc^ purification and seeding activity

PrP^Sc^ fibrils were purified from the pooled hindbrains of 11 sheep (*Ovis aries)* of the scrapie prion-susceptible A_136_R_154_Q_171_ PrP^C^ sequence (ARQ, homozygous) as confirmed by Sanger sequencing of *PRNP* (table S1). All sheep were born to ewes naturally infected with classical scrapie and were maternally descended from one of two founder cases (fig. S1). The occurrence of classical scrapie across generations is consistent with periparturient transmission, primarily through oral exposure to prions in placenta and birth fluids (*17*). All sheep exhibited progressive clinical signs consistent with classical sheep scrapie, which was further validated by PrP^Sc^ immunostaining and hematoxylin counterstaining of the obex (fig. S2A). SDS-PAGE silver-stained gels of the final product showed high-purity proteinase-K (PK) treated PrP^Sc^ (fig. S2B) (*18*) that was confirmed by PrP-specific immunoblotting (fig. S2B). A real-time quaking-induced conversion (RT-QuIC) assay determined that the infectious prion titer was ∼8.5 log seeding dose (SD)_50_/mg of protein, verifying the seed competency of the purified PrP^Sc^ used for cryo-EM. (fig. S2C).

### Cryo-EM, single-particle analysis, and helical reconstruction of 3D density map

Cryo-EM imaging of sheep PrP^Sc^ revealed single, crossing, and laterally bundled fibrils (Fig. 1A), mirroring negative-stain morphologies (fig. S2D). We carried out helical reconstruction using RELION, with imaging and processing parameters detailed in Materials and Methods and Table 1. Following manual picking of start-to-end coordinates for distinct fibrils, we extracted the initial particle set using a 19 Å inter-box distance. Fast Fourier transformation of the micrographs (Fig. 1A) displayed a ∼4.75 Å meridional reflection (Fig. 1B). This regular axial repeat corresponds to the β-sheet inter-rung spacing characteristic described previously (*3, 9–13*). Reference-free 2D class averages from a dataset of 408,332 particles displayed the crossover points and density twists along the fibril axis (Table 1, fig. S3A). We set the initial helical parameters to a −0.317° twist and a 4.75 Å rise, yielding a crossover distance of 2,700 Å. Orthogonal striations observed within these 2D classes (fig. S3B) produced an ∼4.8 Å axial signal in their respective Fourier transforms (fig. S3C). Subsequent 3D classification isolated a single major fibril architecture (Fig. 1C). High-resolution refinement of this dominant scrapie core reached 1.94 Å (Fig. 1D, fig. S3D). The converged helical parameters were a -0.526° twist and a 4.79 Å rise, corresponding to an ∼1,640 Å crossover distance (Fig. 1E, Table 1). The rungs stacked orthogonally to the core, propagating along the fibril axis with a regular ∼4.79 Å spacing. Similar to *ex vivo* CWD and rodent prion models (*3, 9–13*), local resolution was lowest at the tip of the fibril (Fig. 1D), which maps to the disulfide arch in the atomic structure (Fig. 2C). Finally, the map sufficiently resolved backbone carbonyl oxygens to unambiguously assign a left-handed fibril twist, in agreement with other brain-derived prion structures (*3, 9–13*).

**Table 1:**
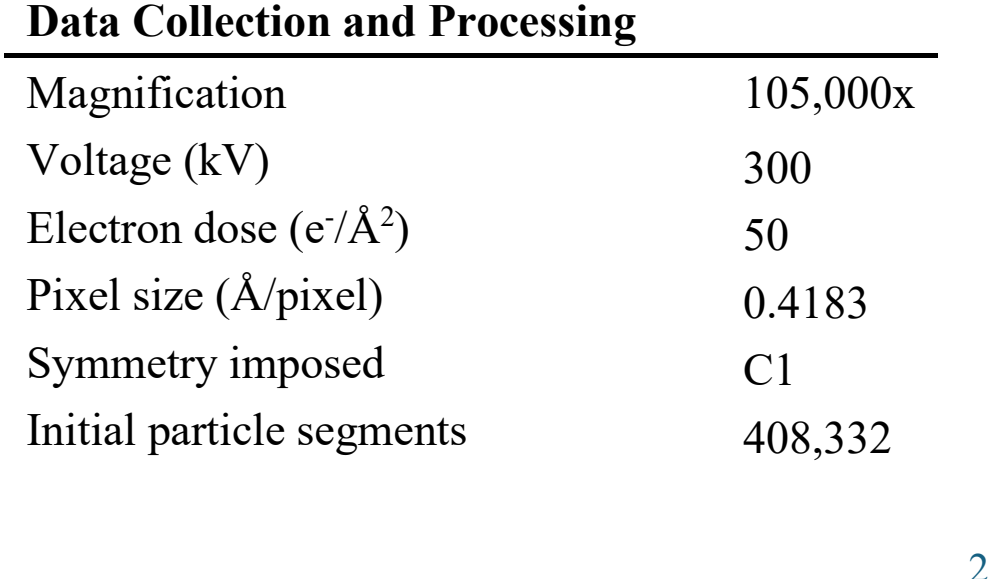
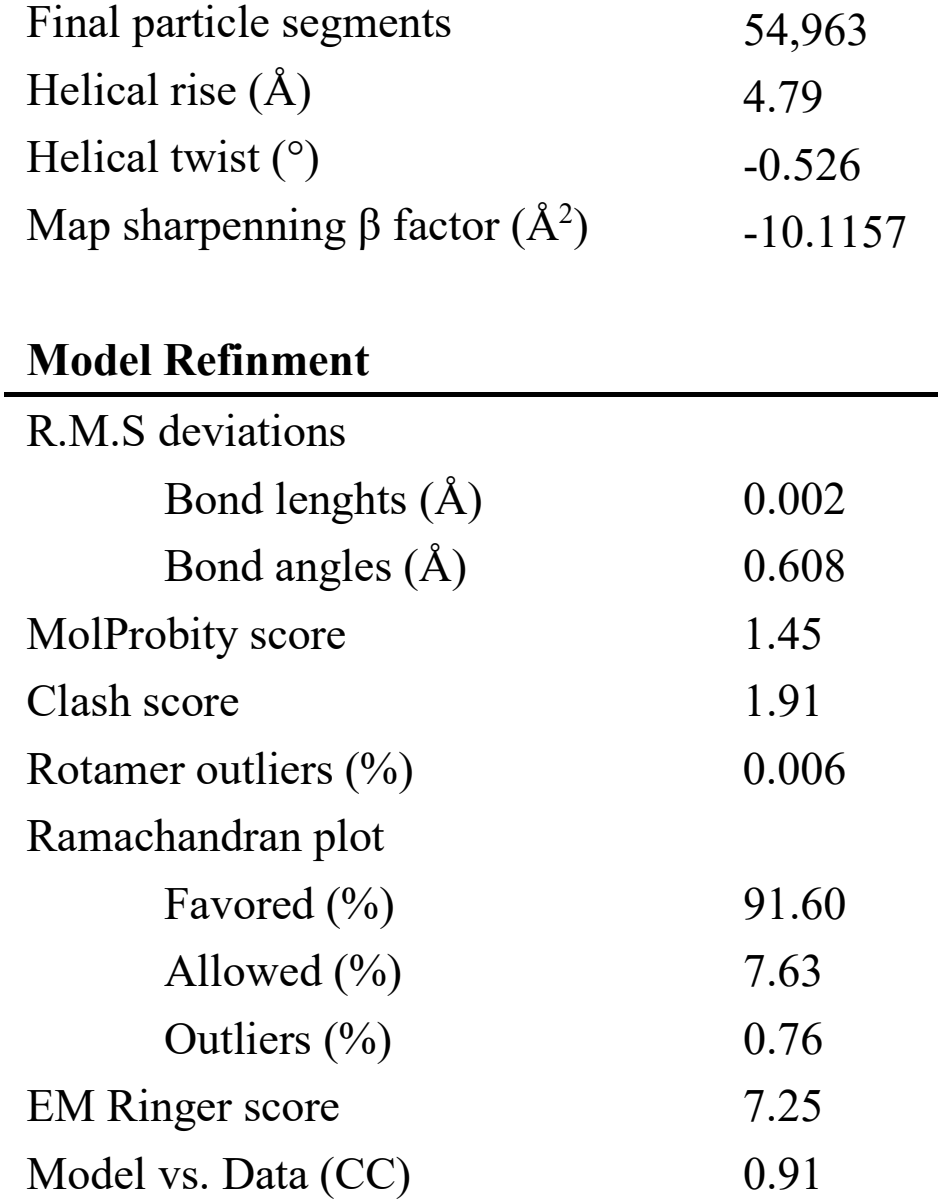
Cryo-EM data, helical processing, and model refinement and validation.

**Fig. 1.**
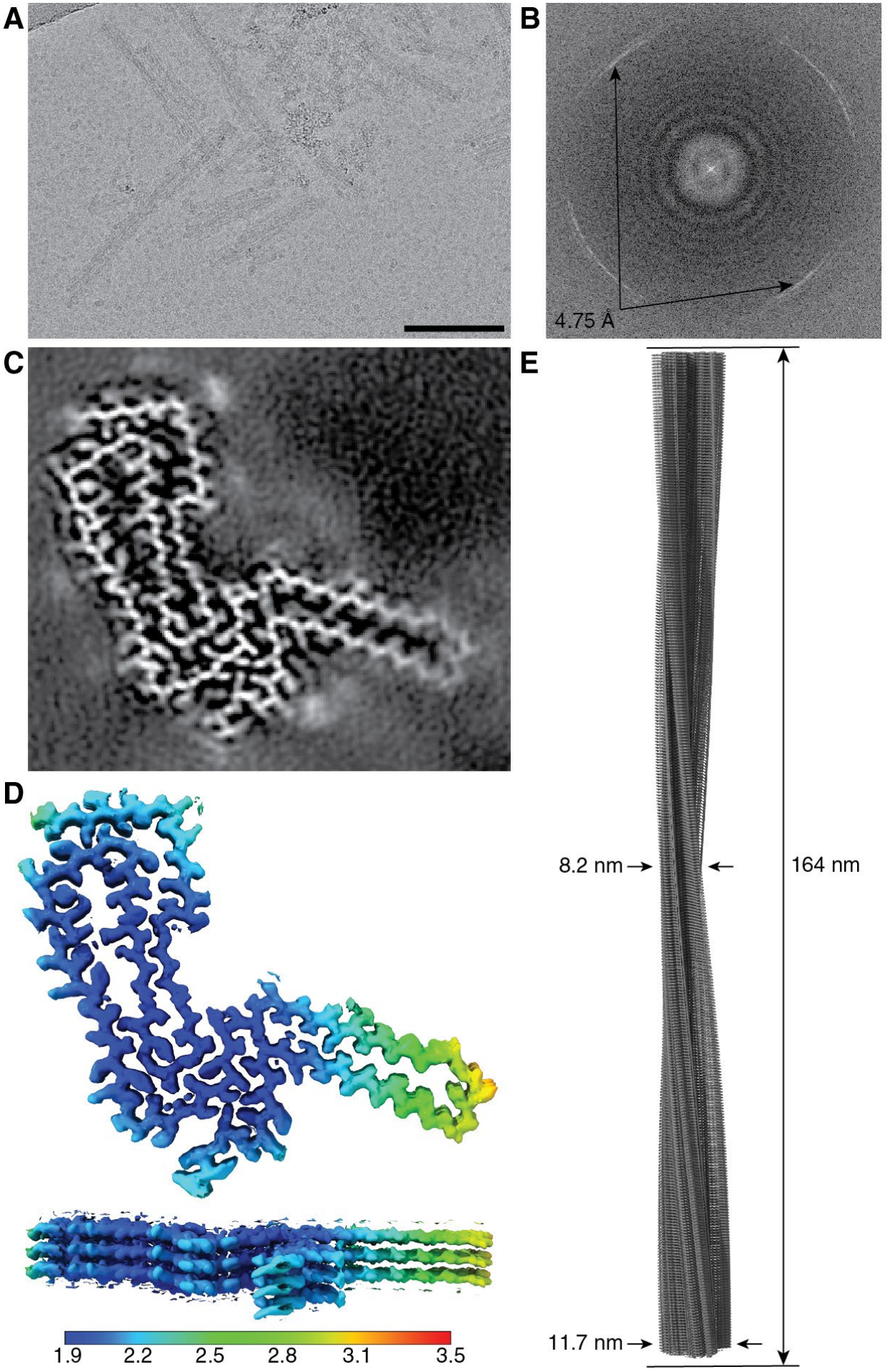
Cryo-EM images of ARQ PrP^Sc^ and density map refinement. (**A**) A representative cryo-EM image of sheep PrP^Sc^ fibrils. Bar 200 nm. (**B**) Fourier transformation of (A) with intensities (black arrows) corresponding to the spacing between monomers. (**C**) Final cross-section of the density map derived from the cryo-EM helical reconstruction. (**D**) Local resolution map of the cross-section and side view. Resolution is indicated on the color bar in Å. (**E**) Density map projection elongated to correspond to 180° twist along the axis, with annotated widest and thinnest parts, and twist length.

**Fig. 2.**
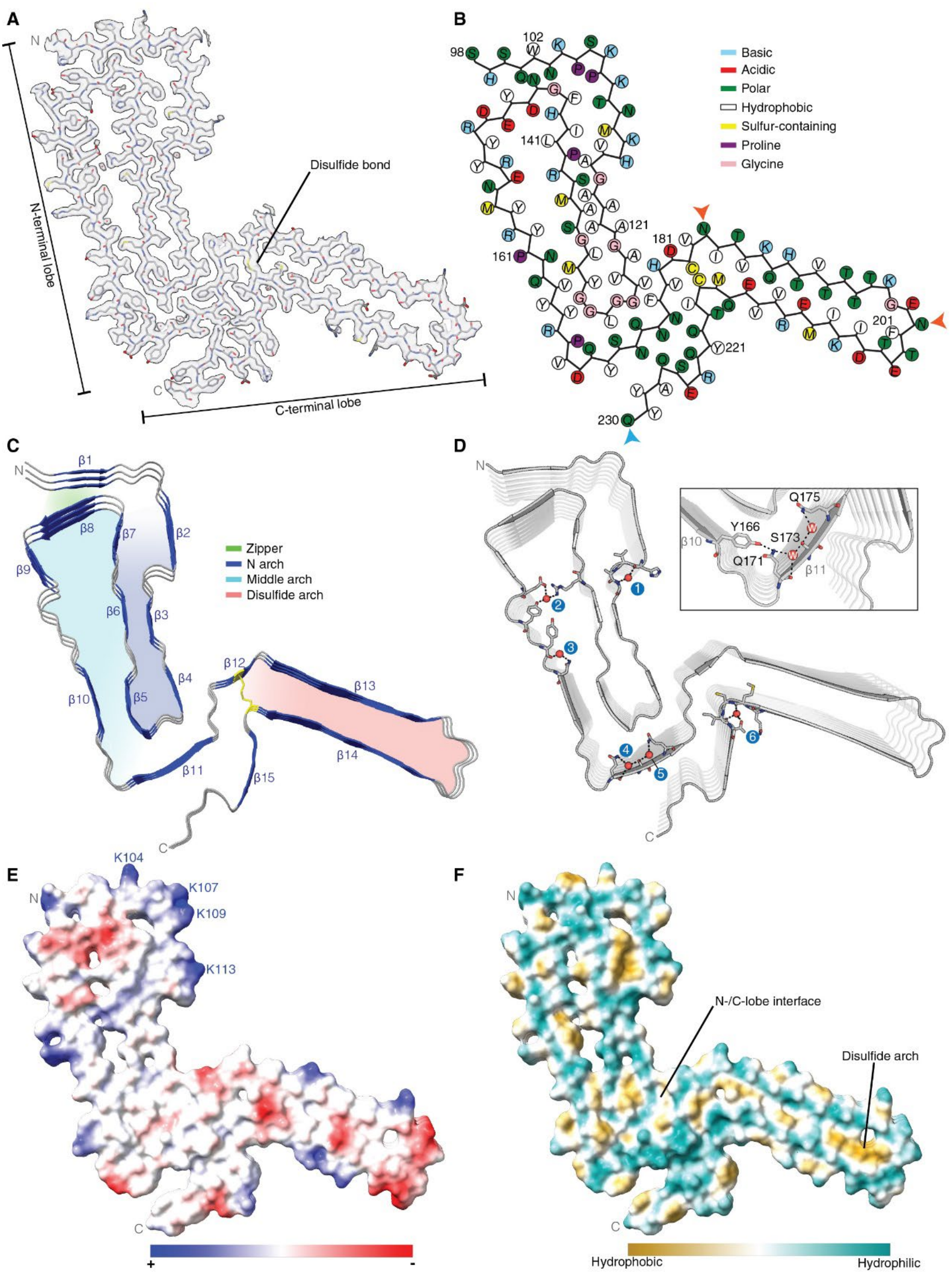
Features of the ARQ sheep PrP^Sc^ structure. (**A**) Individual amino acids (98–230) threaded into the cryo-EM map. N- and C-lobes are labeled, with the disulfide bond indicated. (**B**) Schematic of core residues with relative orientation to the backbone (N-linked glycosylation sites - red arrowheads, glycophosphatidyl inositol (GPI) membrane anchor addition site - blue arrowhead). (**C**) Structural motifs (color as indicated), beta-sheets (blue), and disulfide bond (yellow). (**D**) Cartoon model with six identified water sites (numbered). Inset: Water bridge between water molecules and residues 166, 171, 173, and 175. (**E**) Coulombic charge of the model. Lysine residues comprising the central lysine cluster are labeled. Charge as indicated in the color bar. (**F**) Kyte-Doolittle hydrophobicity surface as indicated in the color bar.

### Atomic model of the sheep scrapie prion

The atomic model of the PrP^Sc^ PK-resistant core was constructed by fitting residues 98–230 of the ARQ sheep scrapie sequence into the electron density map. (Fig. 2A and B). The refined, best-fitting model showed no prohibitive steric clashes or other violations of fundamental rules of protein conformation, as indicated in Table 1. Each largely planar monomer spanned the entire fibril cross-section, with backbone arches and loops named for similar motifs in previously solved rodent-adapted scrapie prion structures (Fig. 2C) (*3, 9, 10*). Notably, there was a very short dry steric zipper between the N-terminus and the head of the middle arch, comprised of polar residues Q101, N146, and N103; N-proximal (N), middle, and disulfide arches; and a central interface connecting the major N-terminal (N) and C-terminal (C) lobes of the fibril cross-section.

As we have seen with previous *ex vivo* prion structures, there were peripheral densities that we were not able to ascribe to polypeptide (fig. S4) (*3, 9–13*). Some were adjacent to attachment sites for N-linked glycans at positions N184 and N200 (fig. S4, red arrowheads) and the glycophosphatidylinositol (GPI) membrane anchor (fig. S4, blue arrowhead), while others were adjacent to axial stacks of cationic amino-acid residues (near the central lysine cluster; K104, K107, K109 and K113). Additional densities were also observed near solvent-exposed arginine residues (R159, R167, and R223; fig. S4, black arrowheads). The latter might be polyanions that are peripherally associated *in vivo* or exchanged for such cofactors during purification and specifically after PK digestion. Other apparently non-protein densities were present in the interior of the core, some of which can be ascribed to immobilized water molecules (Fig. 2D). There were six identified hydration sites which spanned from the N-arch to the end of the disulfide arch (Fig. 2D). Notably, a persistent hydrogen-bonding network was observed at the end of the middle-arch between two water molecules and the side chains of residues Y166, Q171, S173, and Q175 (inset of Fig. 2D).

### Comparisons to previously determined prion structures

Although the sheep ARQ prion model shared several main structural motifs with the known rodent-adapted scrapie structures (*3, 9–12*), there were also notable differences in conformation within identified motifs (Fig. 3A). Pairwise comparison with the Amyloid Packing Difference (APD) (*19*) from ARQ sheep scrapie increases from ME7 (28%), through a22L (44%), aRML (53%), RML (54%), and 263K (56%), to the largest for CWD (88%) (Fig. 3C and fig. S6, S7). Interestingly, in the rodent-adapted strains these differences localize to the C-lobe, whereas N-lobe packing is largely retained. However, in CWD, differences are found throughout the structure (fig. S6 and S7). The N-arch (residues ∼111-144, sheep numbering), which contains a majority of hydrophobic residues, is one point of conformational divergence between strains. The head of the N-arch in the mouse prion strains RML, GPI-anchorless RML (aRML), and the hamster 263K prion strain shares an anvil-like shape, sharply bent at residue 114 (Fig. 3, arrow). This differs substantially from the more elongated N-arches of ARQ sheep scrapie and the mouse prion strains ME7 and GPI-anchorless 22L (a22L) with more unique contacts compared to ARQ sheep scrapie. In CWD prions in deer, the N-lobe rotates 180° relative to the C-lobe.

**Fig. 3.**
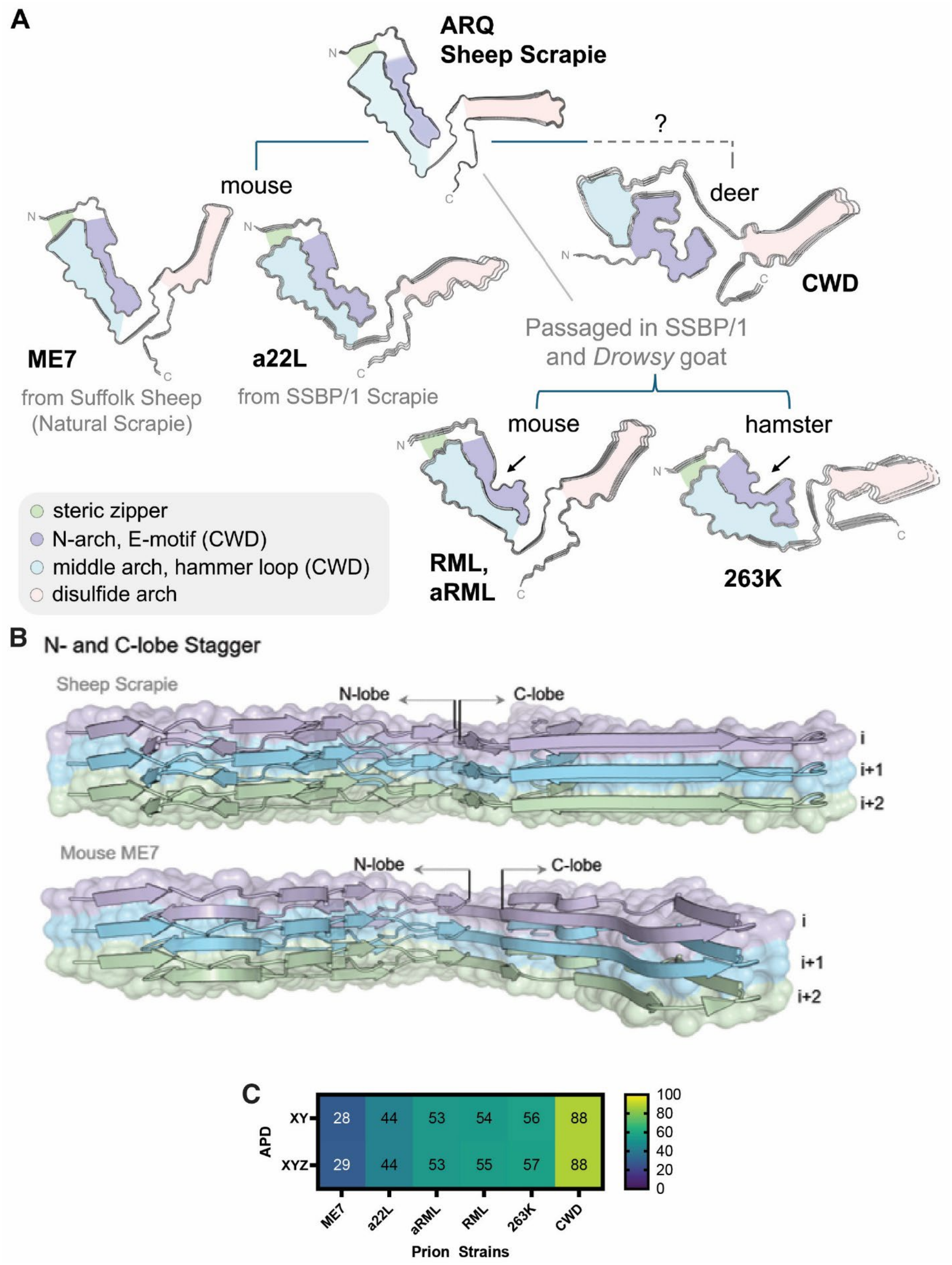
Comparison of ARQ PrP^Sc^ to other PrP^Sc^ structures. (**A**) Structural comparison of ARQ PrP^Sc^ to CWD and rodent-adapted, scrapie-derived strains ME7 (PDBID: 8A00), a22L (PDBID: 8EFU), RML (PDBID: 7QIG), aRML (PDBID: 7TD6), and 263K (PDBID: 7LNA). Lines represent passaging through different hosts. The dashed line to CWD represents an unknown connection to ARQ PrP^Sc^. The arrow indicates a bend in the N-arch of RML, anchorless RML (aRML), and 263K. Analogous structural motifs (steric zipper, N-arch/E-motif, middle arch, disulfide arch) are color-coded as indicated. (**B**) Surface models of ARQ and ME7 PrP^Sc^ strains. A trimer of the ARQ (top panel) and ME7 (bottom panel) PrP^Sc^ structures. Each monomeric rung is presented in a different color and labeled accordingly (i, i+1, i+2) with indicated N- and C-lobes. (**C**) Heatmap based on APD of ARQ sheep scrapie compared to other prion structures. XYZ-APD values are within 1% of XY in all comparisons.

Additionally, in CWD, the motif proximal to the N-terminus, more aptly named the E-motif (Fig. 3A), is markedly different from that of both rodent-adapted prion strains and sheep scrapie. Compared to ARQ sheep scrapie, it has 54 right-left flips and101 unique intramolecular contacts (fig. S7), with APD suggesting no shared core packing (*19*).

The conformational variations in the N-arch impact the hydrophobic interface between the N- and C-lobes, which in turn dictates the gradient of the stagger in the fibril’s cross-section. Unlike the pronounced stagger observed between the N-and C-lobes of most rodent-adapted scrapie strains (*3, 9, 10*); the sheep scrapie structure is nearly planar as residues in the N-lobe interact with C-lobe residues on the same (i) and subsequent (i+1) monomeric chains. The stagger is strikingly similar to that of the ME7 strain (*12*) (Fig. 3B). Furthermore, the N-lobe of the sheep scrapie structure is nearly superimposable to that of ME7. APD comparison of the structures (*19*) further underlines structural convergence of the N-lobes, as all intramolecular contacts (except for a long-range interaction between Y149 and M153 in ME7) are retained despite a difference of five residues between the sheep and mouse sequences (Fig. 4A). Interestingly, ME7 is the only mouse prion strain that was derived by inoculating spleen homogenate from a natural case of scrapie in Suffolk sheep directly into mice. Other rodent strains underwent a series of passages through sheep, sheep and goats, mice and, in the case of 263K, hamsters (*20*). APD comparison of the number of unique contacts in the N- and C-lobes suggests that the N-lobe is more conserved following passage across species.

**Fig. 4.**
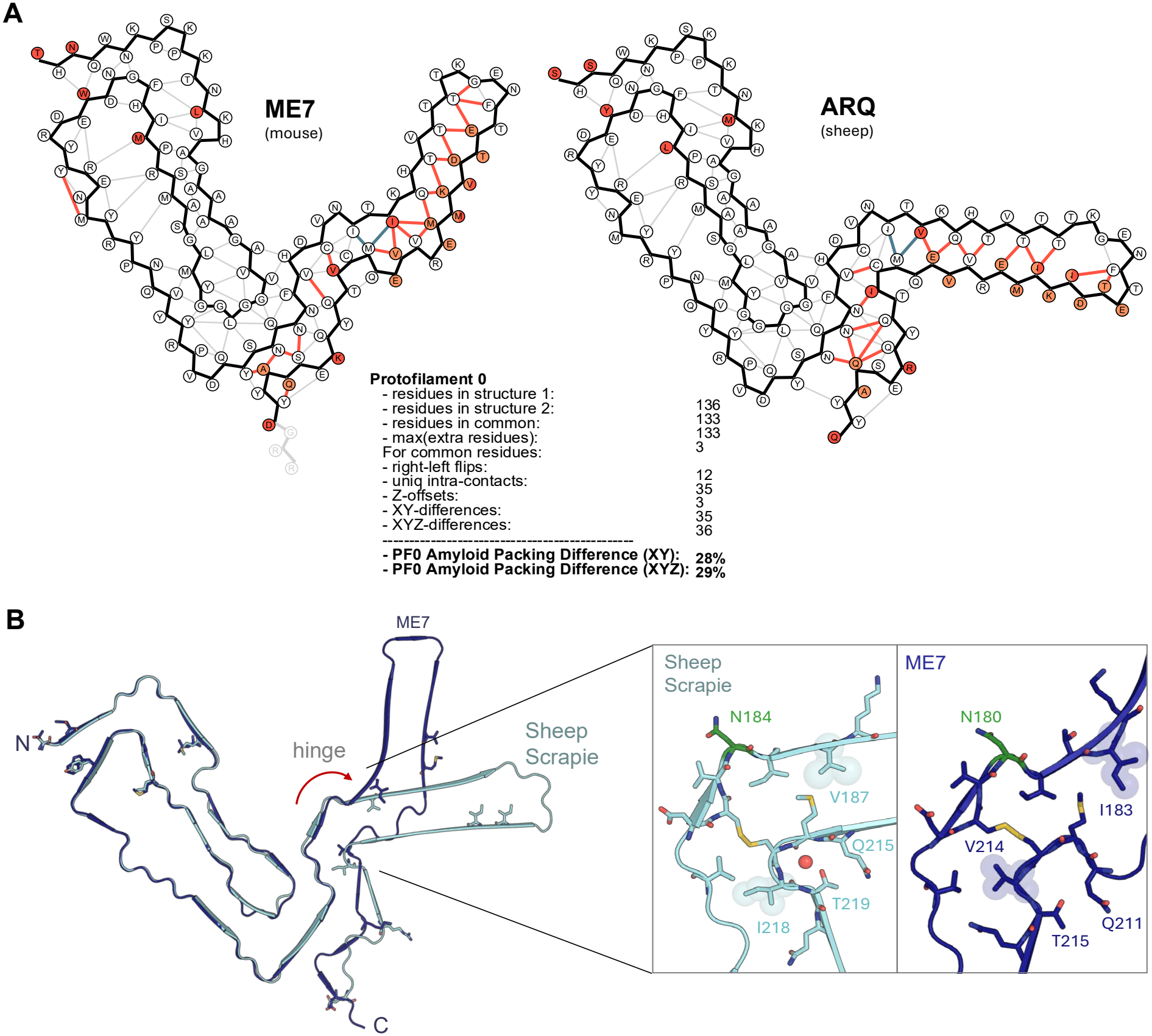
Comparison of ARQ PrP^Sc^ to ME7 PrP^Sc^. (**A**) Amyloid packing difference (APD) between ME7 and ARQ strains. White, red, or orange circles indicate common residues, mutated residues, or residues that are right-left flipped, respectively. Common contacts between the two structures are depicted with gray lines, unique intramolecular contacts are indicated with orange lines, and contacts offset in the Z-plane by 1 are shown in turquoise. (B) Structural overlay of ME7 and ARQ strains with residue mismatches shown in licorice representation. Inset depicts variations in packing within the hinge region. Red sphere shows immobilized water density.

The middle arch (residues ∼144-169) is structurally conserved among the ARQ and rodent-adapted strains, with modest variations observed around the head of the N-arch and in the latter portion of the middle arch of 263K, specifically in residues 128-134 and 159-166 (hamster numbering). In CWD, the middle arch (hammer loop) is less elongated and does not form an N-proximal steric zipper (Fig. 3).

The backbones of the various strains further diverge after the disulfide bond (residues C182 and C217), at the start of the disulfide arch, where most unique APD contacts are located (Fig. 4A, fig. S6 and S7). Structural differences both in the shape of the disulfide arch and the width of the ‘V’-shaped cleft between the N- and C-lobes (ranging from ∼52 Å to ∼88 Å from residues 103 to 192) are observed among all the PrP^Sc^ structures solved to date. The disulfide arches of ME7 and ARQ begin to diverge after a sequence mismatch at residue V187 (sheep) or I183 (mouse). Furthermore, APD analysis indicates an offset in the hydrophobic packing between the mismatched residues and neighboring isoleucine and methionine residues (Fig. 4A, turquoise lines). The difference in stagger is likely consequential for the position of the hinge (Fig. 4B) and packing of the residues around the disulfide bond. After the first glycosylation site (N184, sheep; N180, mouse), isoleucine and methionine form contacts spanning across the rungs of the fibril, which offset the hydrophobic packing between methionine and either V187 in sheep or I183 in mouse (Fig. 4B, inset). The acute angle of the ARQ disulfide arch is also bolstered by the coordination of a water molecule (Fig. 4B, inset) on the C-terminal side of the disulfide bond, nestled between Q215/211 and T219/215 (sheep/mouse), which are approximately 5 Å apart.

### Structural basis for resistance of ARR sheep to classical scrapie infection

Given the well-known resistance of ARR sheep to classical scrapie (*16, 21*), we sought to understand how a single residue substitution (Q171R, i.e., glutamine to arginine) renders ARR sheep highly resistant compared to ARQ sheep. The cumulative effect of stacking cationic R side chains along the fibril axis in a buried environment might be destabilizing due to lack of charge compensation.

The loop at the end of the middle arch leading to the central interface contains an extensive hydrogen-bonding network between residues Y166, Q171, S173, and Q175 (Fig. 5A). Specifically, water molecules bridge Q171 and the hydroxyl of S173 (Fig. 5 A, B), as well as S173 and Q175, facilitating both intra- and intermolecular interactions for all the core chains. The hydroxyl of Y166 forms a hydrogen bond with the Q171 side chain, which helps orient it toward the bridging water. Additional stability is provided along the fibril axis by the aromatic ladder of Y166 and the intermolecular hydrogen bonding of the Q175 side-chain amides.

**Fig. 5.**
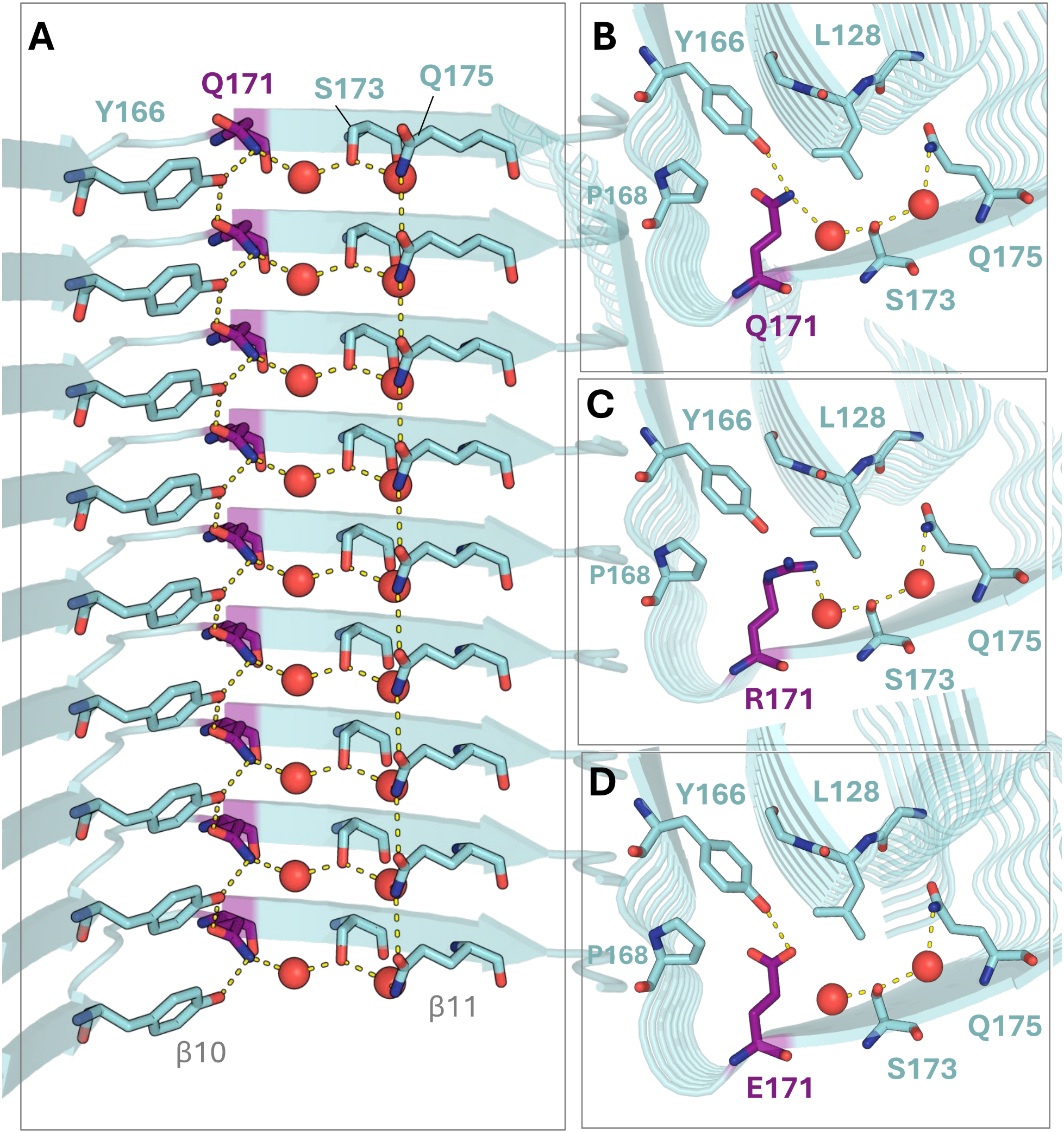
*In silico* mutagenesis of site 171 of ARQ PrP^Sc^. (**A**) Side view of core chains of ARQ PrP^Sc^ depicting hydrogen bonding network (yellow dashed lines). Q171 is in purple and water molecules are illustrated as red spheres. (**B**) Top view of site Q171 with residues 166, 168, 171, and 173 depicted in licorice representation. Water molecules are shown as spheres. (**C**) Top view of site R171 with residues 166, 168, 171, and 173 depicted in licorice representation. Water molecules are shown as spheres. (**D**) Top view of site E171 with residues 166, 168, 171, and 173 depicted in licorice representation. Water molecules are shown as spheres.

When arginine is modeled at position 171 (Fig. 5C), the positioning of the arginine side chain prevents it from forming a hydrogen bond with Y166. Although hydrogen bonding with the Q171-proximal water is still possible, the orientation of the R171 side chain will likely vary in the core chains as steric pressure is introduced by adjacent L128 of the N-arch. This is in addition to the uncompensated charge of the guanidinium group stacked at the 4.8 Å backbone spacing. Lack of organization in the arginine side chain may also disrupt the aromatic stacking of Y166, further destabilizing the region. However, further analysis is needed to determine how R171 dynamics may propagate through the water bridge.

The polymorphism at position A136V, i.e., alanine to valine, notably modulates susceptibility to sheep scrapie and the length of the incubation period (*16*). This mutation occurs in the tightly packed middle of the N-arch, between β-sheets 3 and 6 (Fig. 2C and fig. S5). The modeled position of residue 136 between β-rich segments may suggest that A136V could alter local packing. Valine’s larger nonpolar side chain could favor hydrophobic burial during association (*22*), while altered β-strand propensity could favor aggregation-compatible conformations (*23*). Together, these effects may shift the propensity of nonnative PrP toward aggregation (*24*).

### Implications for mechanism of human resistance to classical scrapie

There is no epidemiological or experimental evidence supporting the transmission of classical sheep scrapie into humans (*25, 26*). To gain insight into the basis for this apparently substantial human resistance to classical sheep prions, we aligned consensus sheep and human PrP^C^ amino acid sequence (Fig. 6A) over a cross-section of our model for the sheep ARQ prion (Fig. 6B).

**Fig. 6.**
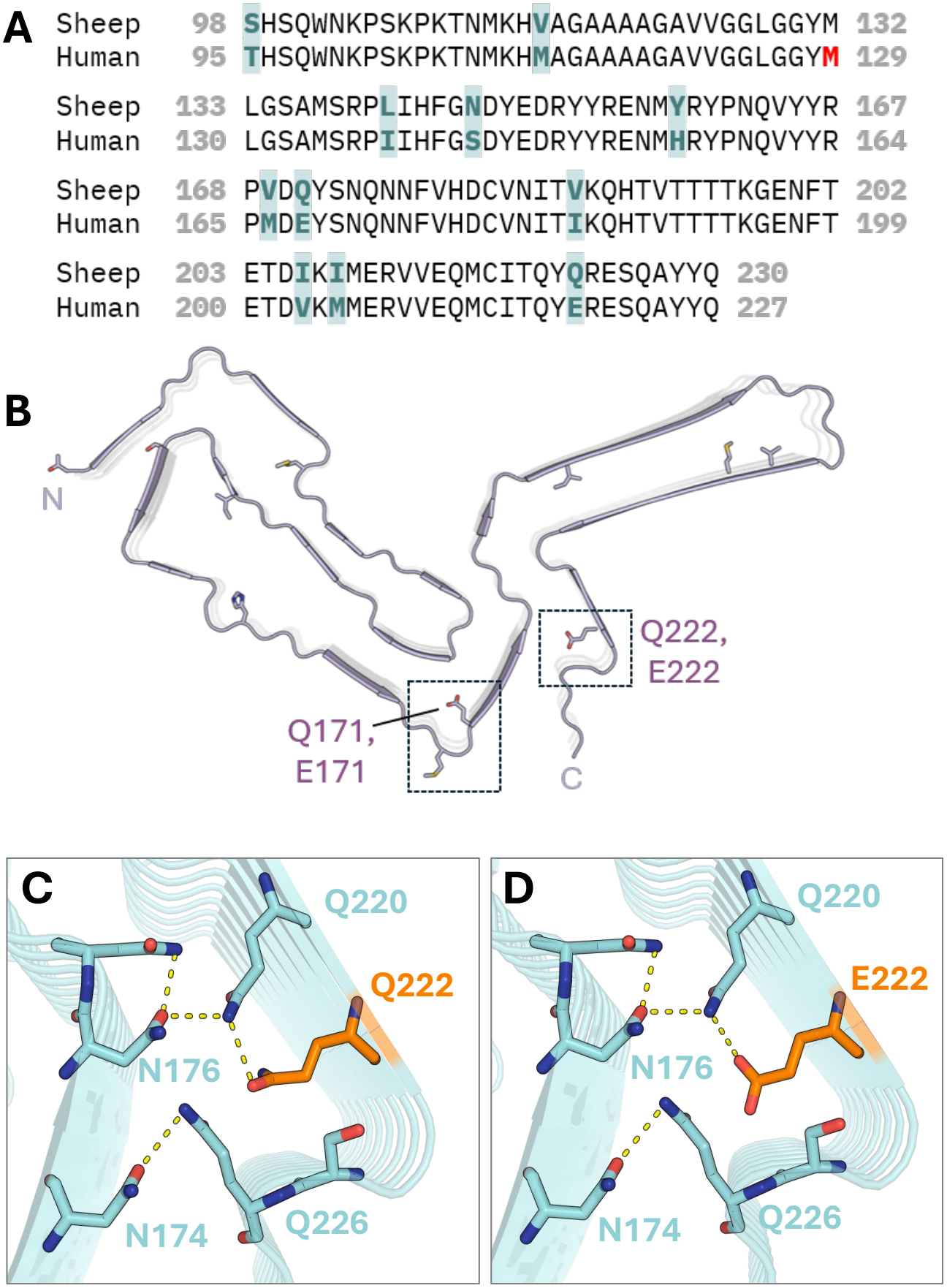
Human prion sequence and *in silico* mutagenesis of site 222 of ARQ PrP^Sc^. (**A**) Sheep (*Ovis aries*) and human prion sequence alignment. Differences are in teal and the position of the human M129V polymorph is shown in red. (**B**) The ARQ structure with human residues shown in licorice. (**C**) Top view of site Q222 with residues 176, 220, 222, 174, and 226 depicted in licorice representation. Polar contacts are shown with dashed yellow lines. (**D**) Top view of site E222 with residues 176, 220, 222, 174 and 226 depicted in licorice representation. Polar contacts are shown with dashed yellow lines.

Within the ordered core of the ARQ prion, the human M129 and V129 PrP polymorphs differ from the sheep ARQ sequence at 11 and 12 positions, respectively (Fig. 6A).

Particularly notable were the Q171E and Q222E substitutions (sheep numbering) in which negatively charged, carboxylate E (glutamate) side chains would have to be buried in tightly packed interior spaces lined with polar, but otherwise uncharged residue side chains (Fig. 5D). These configurations are analogous (albeit with oppositely charged side chains) to those described above for the sheep scrapie-resistant ARR genotype afforded by the need to bury a charged R side chain at residue 171. The glutamate residues on the terminal chains are well hydrated; however, it may be possible that buried glutamates retain their protons at physiological pH due to anomalously high pKa values. Charge neutralization, either through the retention of carboxylic protons or via hydrogen bonding with buried water molecules, may lend some structural stability to the end of the middle arch. However, the fidelity of the water-bridge depends on sustained hydrogen bonding either with Y166 or S173-proximal water molecules which will likely vary with protonation state (Fig. 5D).

The glutamic acids at position 222 (Fig. 6C, D) are in a much larger polar pocket which spans approximately 14 Å and is composed of asparagine and glutamine residues (N174, N176, N177 and Q220, Q226). Q222 fits well in the pocket which is reminiscent of a steric zipper. However, in the human sequence (E222), many of the buried glutamic acids may have elevated pKa values and thus remain protonated at physiological pH. Deprotonated glutamic acids may form stabilizing polar contacts with neighboring Q220 and Q226, thus reducing disruption of the β-sheet and mirroring some of the same intramolecular contacts indicated in the ADP analysis of ARQ (Fig. 4A). Although the solvated E222 on the terminal chain maintains polar interactions, dynamics of E222 in the core chains may be crucial as the intermolecular hydrogen bonding of Q222 is perturbed.

### Perspectives on interspecies prion transmission

Our structure of scrapie prions provides the highest resolution structure to date for a highly infectious *ex vivo* prion (*3, 9–13*). The high resolution enabled the identification of water molecules coordinating with residues at the end of the middle arch, allowing for sterically unhindered stacking of individual PrP^Sc^ molecules, providing structural stability to the fibril (Fig. 2D). Disrupting the coordination of water molecules within the loop at the end of the middle arch may destabilize the fibrillar architecture, likely negatively impacting faithful templating of PrP^C^ to PrP^Sc^ and fibril growth. Thus, our findings suggest not only a structural mechanism for resistance to prion infection whereby coordination of water molecules with key amino acids is needed to stabilize the final fibril structure, but also how even minor differences in PrP sequence can be critical.

Structural comparison of natural sheep scrapie prions to previously solved rodent-adapted sheep scrapie prions has enabled us for the first time to assess how prion structure may change following passage through different species. Scrapie isolates in the United Kingdom gave rise to the rodent-adapted strains RML, aRML, 22L, a22L, and ME7 (*3, 9–12*). The common overall structural motifs of these UK rodent-adapted strains of scrapie resemble those of our new ovine structure from US sheep (Fig. 3). This suggests a common origin for classical UK and US sheep scrapie, an interpretation consistent with the documented introduction of scrapie into North America from sheep sourced from Great Britain (*27*).

Our results show that the middle arch structure is conserved between sheep scrapie prions and the rodent-adapted prion strains derived from them, while the disulfide arch is more variable (fig. S6 and S7). This suggests that the N-lobe may be more stable and less prone to significant structural variation when crossing species. Interestingly, the N-lobe of the sheep scrapie prion structure is nearly superimposable over that of ME7, the only mouse prion strain biologically cloned from a naturally occurring case of scrapie such as those used to derive the structure reported here (*28*). Other rodent-adapted sheep prion strains were isolated following multiple passages through sheep, goats, mice, or hamsters (*28, 29*) and so likely had more opportunity than ME7 to structurally diverge from natural sheep prions.

## Materials and Methods

### Animal subjects

The brain samples used in this study were collected from eleven naturally infected sheep, the care and use of which were approved by the Institutional Animal Care and Use Committee at Washington State University (Animal Subjects Approval Forms: 3811, 3815, 4547, 4575). All study animals were descended from one of two founder cases diagnosed with classical scrapie and referred by the U.S. Department of Agriculture Animal and Plant Health Inspection Service. The breeds of the founder cases were reported to be Hampshire (New Mexico) and Targhee (Idaho) and both were acquired pregnant to unknown sires. All study animals were of mixed breeding, predominantly with mixed breed sires of either uncertain pedigree or including representation of Suffolk, Hampshire, and Polypay.

Classical scrapie developed naturally in the founders and in all subsequent generations; no animals in this study were experimentally inoculated. The relationships of the studied sheep to the founder cases are shown in fig. S1. Briefly, ten studied sheep (four ewes and six castrated males) were born in the second (n=2), third (n=5), or fourth (n=3) generations to a founder ewe acquired from a scrapie–infected flock in New Mexico, and one studied ewe was born first–generation to a sheep from Idaho that naturally acquired scrapie after joining the quarantined flock. The prion protein genotypes (*PRNP* exon 3) of all sheep were determined by Sanger sequencing. All sheep—founder cases, sires, and all descendants—were homozygous for the same *PRNP* allele, and all encoded an identical mature prion protein sequence matching the *Ovis aries* reference transcript (GenBank: NM_001009481.1), including alanine at codon 136 (A_136_), arginine at 154 (R_154_), and glutamine at 171 (Q_171_). All sheep were euthanized at the onset of progressive clinical signs consistent with early classical scrapie, in accordance with approved humane endpoints.

### Tissue Processing and Immunohistochemistry

Post–mortem tissues were collected within two hours of death and either formalin–fixed or frozen at -80 °C. Scrapie immunohistochemistry (IHC) was performed on formalin–fixed, paraffin–embedded tissues using a protocol established at the USDA National Veterinary Services Laboratory. In brief, 5 µm obex sections were mounted on glass slides, deparaffinized and rehydrated, exposed to 96% formic acid for 5 minutes, and rinsed in Tris buffer (pH 7.6). After neutralization, slides underwent pressurized, heat–induced antigen retrieval (Decloaking Chamber; Biocare Medical) in Target Retrieval Solution (Dako), followed by automated staining on a Ventana Discovery Ultra platform (Roche Diagnostics, Indianapolis, IN) using anti–prion antibody 99 (Anti–Prion kit, Roche Diagnostics, Indianapolis, IN, 760–231) with hematoxylin counterstaining. Whole–slide digital images were acquired at 400× magnification (Leica GT450) and reviewed using QuPath. All sheep were initially diagnosed with classical scrapie based on the characteristic chromogen distribution of disease–associated PrP^Sc^ in the obex. Frozen brains were temporarily removed to a -20 °C freezer for at least 24 hours prior to sharp removal of still-frozen hindbrain samples, which were then shipped overnight on dry ice for purification.

### Sheep PrP^Sc^ fibril purification

Sections of the hindbrain (including the obex region) of eleven sheep (∼20 g in total) were used to isolate sheep PrP^Sc^ fibrils as previously described (*9*) with minor modifications. A 20% w/V homogenate was first prepared from the individual hindbrain regions in phosphate-buffered saline (1x PBS). A volume of 25% sarkosyl and 10x TEND buffer (which at 1x consists of 10 mM Tris-HCl, pH 8.0 at 4 °C, 1 mM EDTA, 133 mM NaCl, and 1 mM dithiothreitol) was added to obtain final concentrations of 10% sarkosyl and 1x TEND. A Roche cOmplete, EDTA-free protease inhibitor tablet was also added to the brain lysate prior to performing the remaining steps as described in (*9*). To remove problematic background observed in negative stain EM images of the prep, we performed an additional sarkosyl extraction of 50 µl of prep material by adding 50 µl of 20% Sarkosyl (final concentration of 10%) and incubating for 2 hours at 37 °C with agitation. This portion of the prep was then re-isolated by ultracentrifugation by first treating with 10% NaCl and then pelleting the material through a 1 M sucrose pad containing 100 mM NaCl, 10 mM Tris-HCl, pH 7.4 and 0.5% Sulfobetaine 3-14 at 240,000 x g for 30 minutes. The resulting pellet was then washed three times with PBS containing 0.5% Sulfobetaine 3-14 followed by subsequent pelleting at 240,000 x g for 30 minutes. The final pellet was reconstituted in 50 µl of PBS containing 0.5% Sulfobetaine 3-14 and dispersed by sonication.

### RT-QuIC assay of purified sheep PrP^Sc^

End-point dilutions of the purified ARQ PrP^Sc^ fibril preparation were performed using the RT-QuIC assay with recombinant Hamster-Sheep (HaS) PrP substrate to measure prion seeding activity (*30*). The RT-QuIC master mix composition was 10 mM phosphate buffer (pH 7.4), 300 mM NaCl, 0.1 mg/mL HaS substrate, and 10 µM thioflavin T (ThT). Reaction buffer (98 µl per well) was loaded into a black 96-well plate with a clear bottom (265301, Thermo Scientific). The protein was filtered through a 100 kD MWCO filter (Pall, OD100C35) immediately before use. 2 µl of purified sheep PrP^Sc^, normal brain homogenates, or serial tenfold dilutions thereof in 0.1% SDS in PBS with 1x N2 supplement (17502048, Gibco) were used to seed quadruplicate reactions. The plates were sealed with sealing tape (232702, Thermo Scientific Nunc) and then incubated in a BMG Fluostar plate reader at 42 °C for 30 h with cycles of 1 min shake (700 rpm double orbital) and 1 min rest throughout the incubation. ThT fluorescence measurements were done at 450 ± 10 nm excitation and 480 ± 10 nm emission.

### Silver stain SDS-PAGE gels

ARQ PrP^Sc^ fibrils were visualized by silver stain analysis. Briefly, lanes containing 0.5µl or 5 µl equivalent volumes of the purified preparation of ARQ PrP^Sc^ fibrils boiled in sample buffer (4 M urea, 4% SDS, 2% β-mercaptoethanol, 8% glycerol, 0.02% bromophenol blue and 50 mM Tris-HCl; pH 6.8) were separated on a 10% BisTris NuPAGE gel (NP0343BOX, Invitrogen). The gel was then fixed in 50% MeOH, 10% acetic acid, and 0.02% formaldehyde, washed with 50% EtOH, and treated for 1 minute with 0.2 g sodium thiosulfate/L. The gel was then treated with a solution containing 2 g/L silver nitrate and 0.037% formaldehyde, then developed in a solution containing 60 g sodium Thiosulfate/L and 0.03% formaldehyde, before stopping the reaction in 50% MeOH and 10% acetic acid.

### Western Blot

ARQ PrP^Sc^ fibrils were detected by immunoblotting with the 505 antibody (*31*). Briefly, lanes containing 0.5 µl or 5 µl equivalent volumes of the purified preparation of ARQ PrP^Sc^ fibrils boiled in sample buffer (4 M urea, 4% SDS, 2% β-mercaptoethanol, 8% glycerol, 0.02% bromophenol blue and 50 mM Tris-HCl; pH 6.8) were separated on a 10% BisTris NuPAGE gel (NP0343BOX, Invitrogen). Protein bands were transferred to a PVDF Transfer Membrane (88518, Thermo Scientific) using an iBlot system (IB401001, Invitrogen) and probed with 505 primary and goat anti-rabbit secondary (111-055-003, Jackson ImmunoResearch Laboratories) antibodies. Bands were then visualized using Attophos AP Fluorescent Substrate (Promega, S1011) according to the manufacturer’s instructions.

### Negative stain EM

Ultrathin carbon on a lacey carbon support film on a 400-mesh grid (01824, Ted Pella, Redding, CA, USA) was glow-discharged for 5 s (Plasma Prep III™ Solid State, SPI Supplies), and 3 µl of purified Sh PrP^Sc^ was added for 1 min. The sample was blotted with filter paper, briefly washed with dH2O, and negatively stained with NanoW (Nanoprobes, Yaphank, NY, USA). The sample was imaged with a Hitachi HT-7800 TEM (Hitachi High-Tech America, Inc., Schaumburg, IL, USA), equipped with an XR-81 camera (Advanced Microscopy Techniques, Woburn, MA), at 80 kV.

### Cryo-EM grid preparation

Quantifoil 1.2/1.3 200-mesh copper grids (Q2100CR1.3, Electron Microscopy Sciences, Hatfield, PA, USA) were glow-discharged using Gatan Solarus Model 950 Advanced Plasma System (Gatan, Inc., Pleasanton, CA, USA) with an oxygen/hydrogen mixture for 10 s. Glow-discharged grids were loaded in the EM GP2 plunge freezer (Leica Microsystems, Wetzlar, Germany) and treated with 3 µl of 0.02% Amphipol A8-35 in PBS. Amphipol was removed by pipette and 3 µl of freshly sonicated (3x 20 s in a cuphorn sonicator at output 4, Misonix Sonicator 3000) ARQ PrP^Sc^ prep was pipetted on the grid. The plunge freezer was set as follows: chamber temperature 22°C and humidity 95%, delay time before blotting 60 s, sample-side blotting 2.5 – 4 s, and post-blotting time 3 s. The sample was plunge-frozen in liquid ethane at - 184°C. Grids were transferred to the clipping station and clipped into Autogrid Rings (11011001, Nanosoft, Coventry, RI, USA).

### Single-particle acquisition

Grids were loaded in G1 Titan Krios (Thermo Fisher Scientific, Waltham, MA, USA) operated at 300 kV. Movies were collected with the Gatan K3 detector equipped with the Biocontinuum Imaging Filter (Gatan, Pleasanton, CA, USA) with 20 eV set slit width. Movies were acquired in correlated double sampling (CDS) and super-resolution modes at a calibrated pixel size of 0.4183 Å (nominal magnification of 105,000x), with a total dose of ∼50 e⁻/Å² per movie, using SerialEM (*32*). The defocus value range was set from 0.5 to 2 µm. A total of 16,615 movies were collected.

### Helical reconstruction

A total of 7,690 movies containing fibrils were imported into RELION 5.0 (*33*). Motion correction was performed using RELION’s own implementation, and CTF estimation was performed using CTFFIND 4.1.14 (*34*). Fibril start-to-end coordinates were manually selected and extracted using a 1,024-pixel box size (binned to 256 pixels) with an inter-box distance of 19 Å. 2D classification was performed in CryoSPARC (*35*). Particles contributing to well-defined 2D classes were selected for further processing. Additionally, the 2D classes were used to estimate the crossover distance. Particles were imported into RELION using UCSF pyEM v0.5 with manual editing of the particle.star files to maintain relevant helical prior information. 2D classification was performed in RELION and the 2D classes were used to generate an initial 3D reference.

3D auto-refinement was performed on segments from the selected 2D classes, followed by 3D classification. Well-aligned 3D classes were selected for subsequent rounds of 3D auto-refinement. The particles were re-extracted using a reduced box size of 896 pixels (binned to 448 pixels) for further 3D auto-refinement. Helical refinement converged to a subunit rise of 4.79 Å and a helical twist of −0.526°. Iterative CTF refinement and Bayesian polishing were performed until resolution estimates stabilized.

Post-processing was carried out using a soft-edged mask encompassing the central 10% of the fibril along the Z-axis, yielding a final resolution of 1.94 Å. Helical symmetry was applied to the post-processed map in real space prior to model refinement. Additionally, the half-maps were used for density modification using RESOLVE CryoEM (*36*) and the resulting real-space symmetrized map was used alongside the post-processed map as a reference during model refinement.

### Model refinement

The atomic model consists of residues 98-230 (132 amino acids) of the protease-resistant core. The a22L (PDB: 8EFU) model was used as a template that was rebuilt into the scrapie density map using Coot (*37*). The model was iteratively refined using Phenix real-space refinement (*38*) and ServalCat (*39*), with manual adjustments being performed in Coot between refinement cycles. Model validation was done in Phenix 1.21.2.5419 using Comprehensive Validation and EM Ringer (*40*). All identified outliers and clashes were corrected in iterative refinements and validations.

### *In silico* mutagenesis and modeling

Residue substitutions were performed with CHARMM-GUI (*41, 42*) utilizing the CHARMM36m (*43*) protein force field with WYF-cation correction (*44*). The protonation states of all titratable residues were assigned by CHARMM-GUI at a pH of 7.4. Additional modeling and figure generation was conducted in Pymol 2.6.0 (*45*).

## Acknowledgements

This work is dedicated to the memory of Dr. Byron Caughey. This was the last structure he solved, and he shared our excitement about its resolution and implications. We are deeply grateful for his scientific insight, encouragement, and enduring influence on this work and on the prion field.

We thank the NIAID RTB EM facility for the support and help with data acquisition and processing. We thank Drs. Elizabeth Fisher and Vinod Nair for suggestions and oversight of the EM facility. We recognize the sustained support provided by numerous animal care staff of the Animal Disease Research Unit and Washington State University.

This research was supported in part by the Intramural Research Program of the National Institutes of Health (NIH). The contributions of the NIH author(s) are considered Works of the United States Government. The findings and conclusions presented in this paper are those of the author(s) and do not necessarily reflect the views of the NIH or the U.S. Department of Health and Human Services.

This research was supported in part by the Agricultural Research Service (ARS). The contributions of the ARS author(s) are considered Works of the United States Government. The findings and conclusions presented in this paper are those of the author(s) and do not necessarily reflect the views of the U.S. Department of Agriculture.

Mention of trade names or commercial products in this article is solely for the purpose of providing specific information and does not imply recommendation or endorsement by the U.S. Department of Agriculture.

## Funding

National Division of Allergy and Infectious Diseases Division Intramural Research project ZIA-AI000580 (BC)

US Department of Agriculture Agricultural Research Service project 2090-32000-042-000-D (DAS)

Mary Hilderman Smith, Zoë Smith Jaye, and Jenny Smith Unruh in memory of Jeffrey Smith: gifts (BC).

The Creutzfeldt-Jakob Disease Foundation (JS)

## Author contributions

Conceptualization: JS, PA, EA, DAS, BC

Methodology: FH, AGH, JS, EA, CLS, PA, DAS

Investigation: AGH, JS, PA, FH, DAS, CLS

Visualization: JS, EA, DAS, PA, FH

Funding acquisition: BC, DAS, JS

Project administration: BC, DAS

Supervision: BC, DAS, SAP

Writing – original draft: BC, EA, JS, PA

Writing – review & editing: All authors except BC

## Competing interests

Authors declare that they have no competing interests.

## Data, code, and materials availability

Atomic model of sheep scrapie is available in the Protein Data Bank (35UQ) and the density map is available in the Electron Microscopy Data Bank (EMD-77196).

## Supplementary Materials

**Fig. S1.**
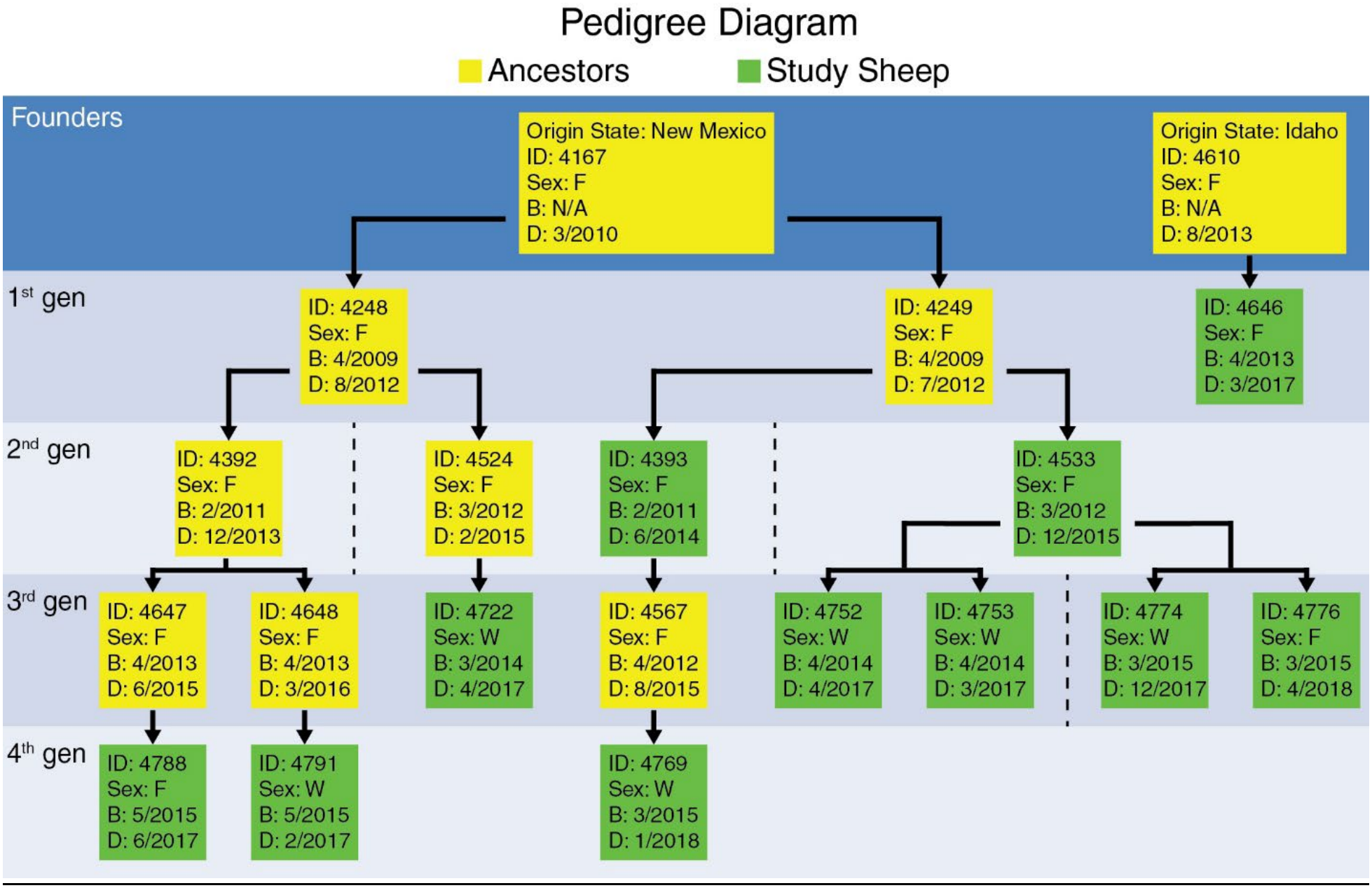
Pedigree diagram of study sheep. The generational relationship of the study sheep (n = 11) to the two founder cases of naturally acquired classical scrapie. Nomenclature: gen = generation born relative to the founder cases, ID = internal animal identification, F = female, W = whether = castrated male, B = month/year of birth, D = month/year of death; N/A = information not available. The studied sheep are shown in green boxes and their ancestors in yellow boxes. Vertical dashed lines separate same-generation progeny born to the same ewe but in different years. Sires are not shown.

**Fig. S2.**
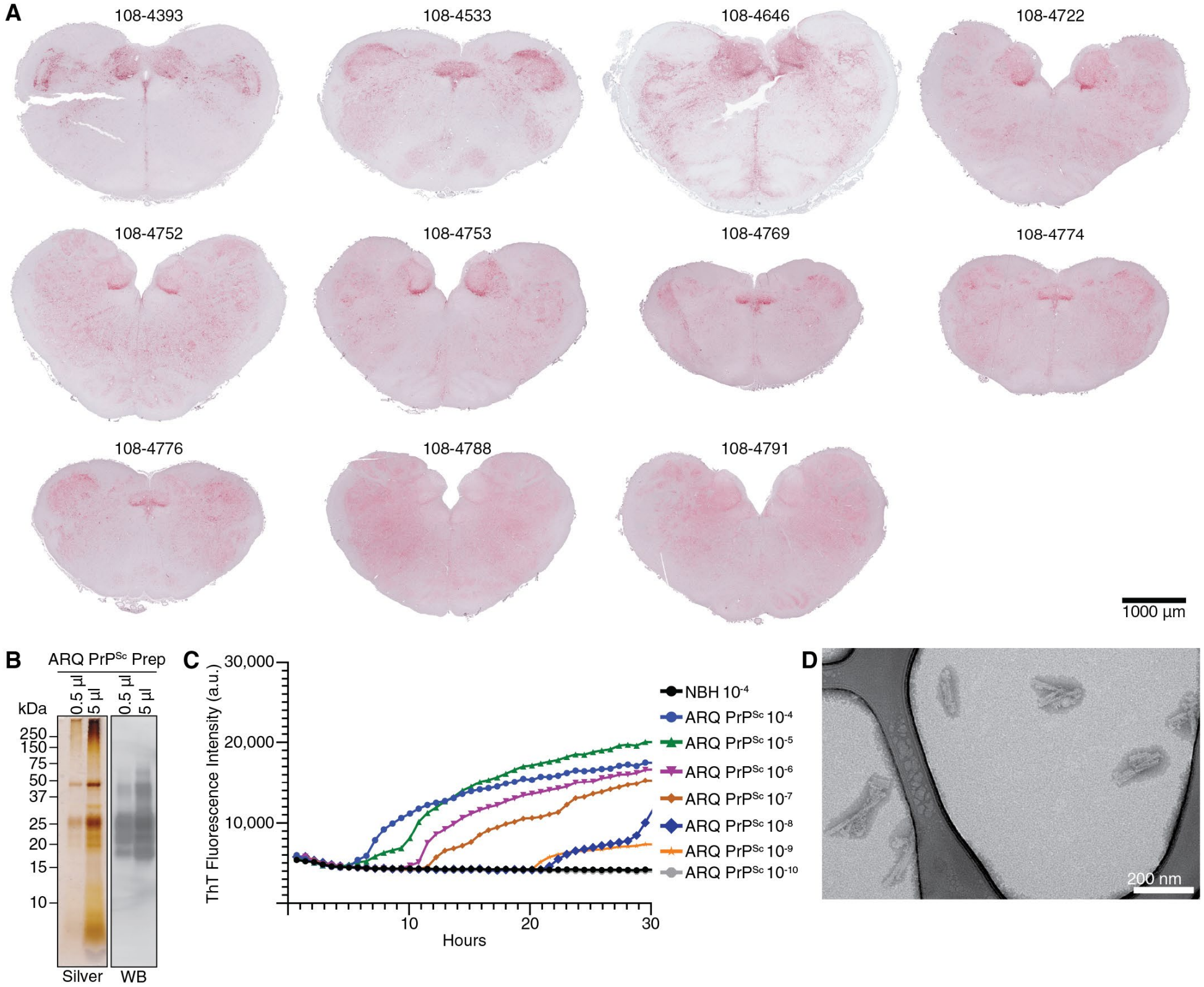
Characterization of sheep PrP^Sc^ fibrils. (**A**) Whole-slide digital scans of thin sections of obex immunostained for PrP^Sc^ (anti-PrP 99, red colored stain) and hematoxylin counterstained. Bar 1000 µm. (**B**) Silver-stained SDS-PAGE gel (left) and western blot developed with R505 prion antibody (right) of purified sheep PrP^Sc^. Protein bands in the range of ∼20-32 kDa represent the three possible PrP^Sc^ glycoforms. (**C**) End-point dilution RT-QuIC of ARQ PrP^Sc^. Traces are of ThT fluorescence intensity mean of quadruplicates in serial decimal dilution of ARQ PrP^Sc^ (as indicated). Normal brain homogenate (NBH) was used as a negative control. (**D**) Negative stain electron microscopy image showing the presence of fibrils in the isolation. Bar: 200 nm.

**Fig. S3.**
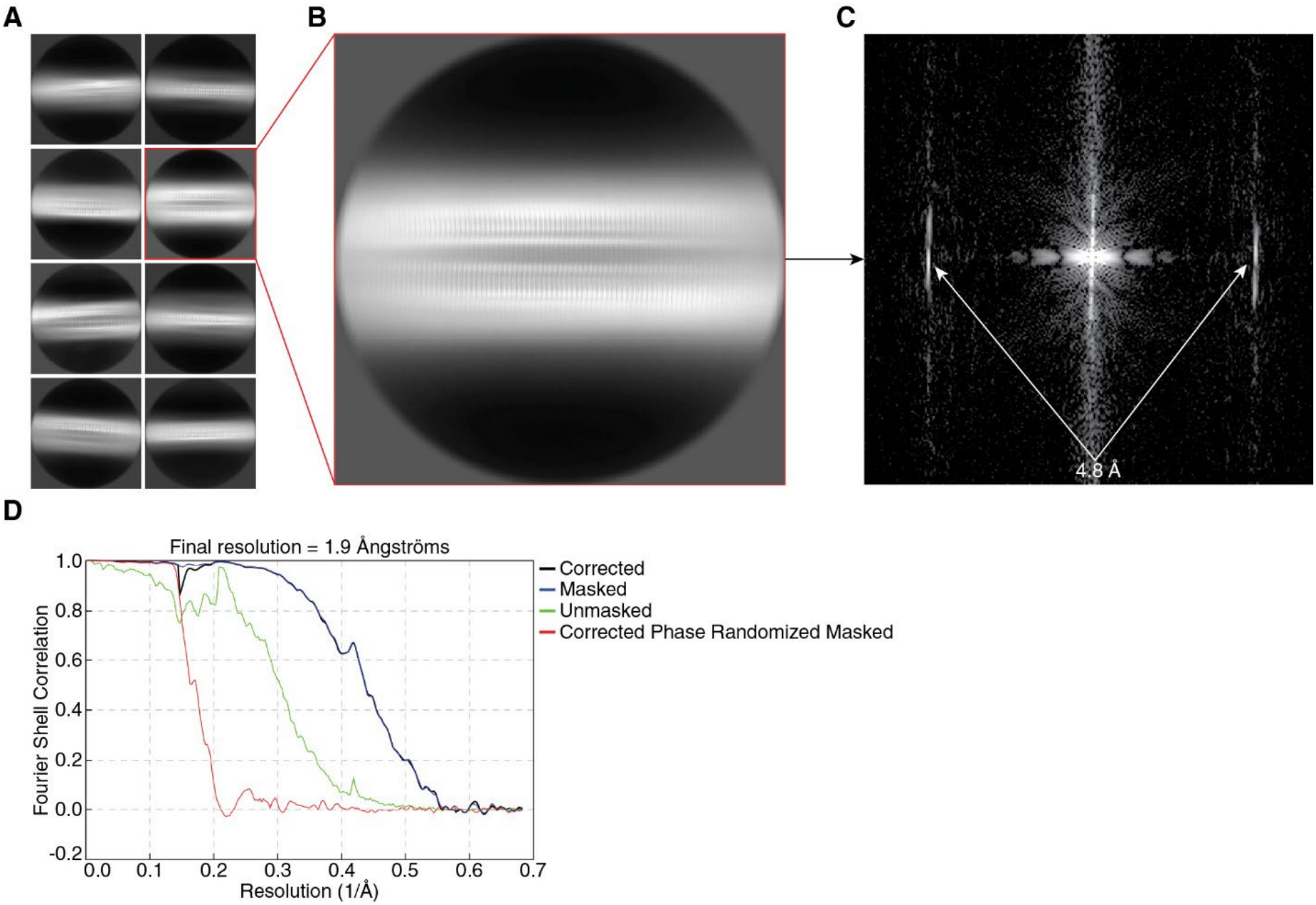
Cryo-EM data processing. (**A**) Representative 2D classes from Relion with (**B**) enlarged 2D class showing a striation of prion monomers in the fibril. (**C**) Fourier transformation of the enlarged 2D class showing intensities (white arrows) which correspond to the 4.8 Å spacing between monomers. (**D**) Gold Standard Fourier Shell Correlation of the final post-processing of 3D refinement showing the highest resolution at 1.94 Å.

**Fig. S4:**
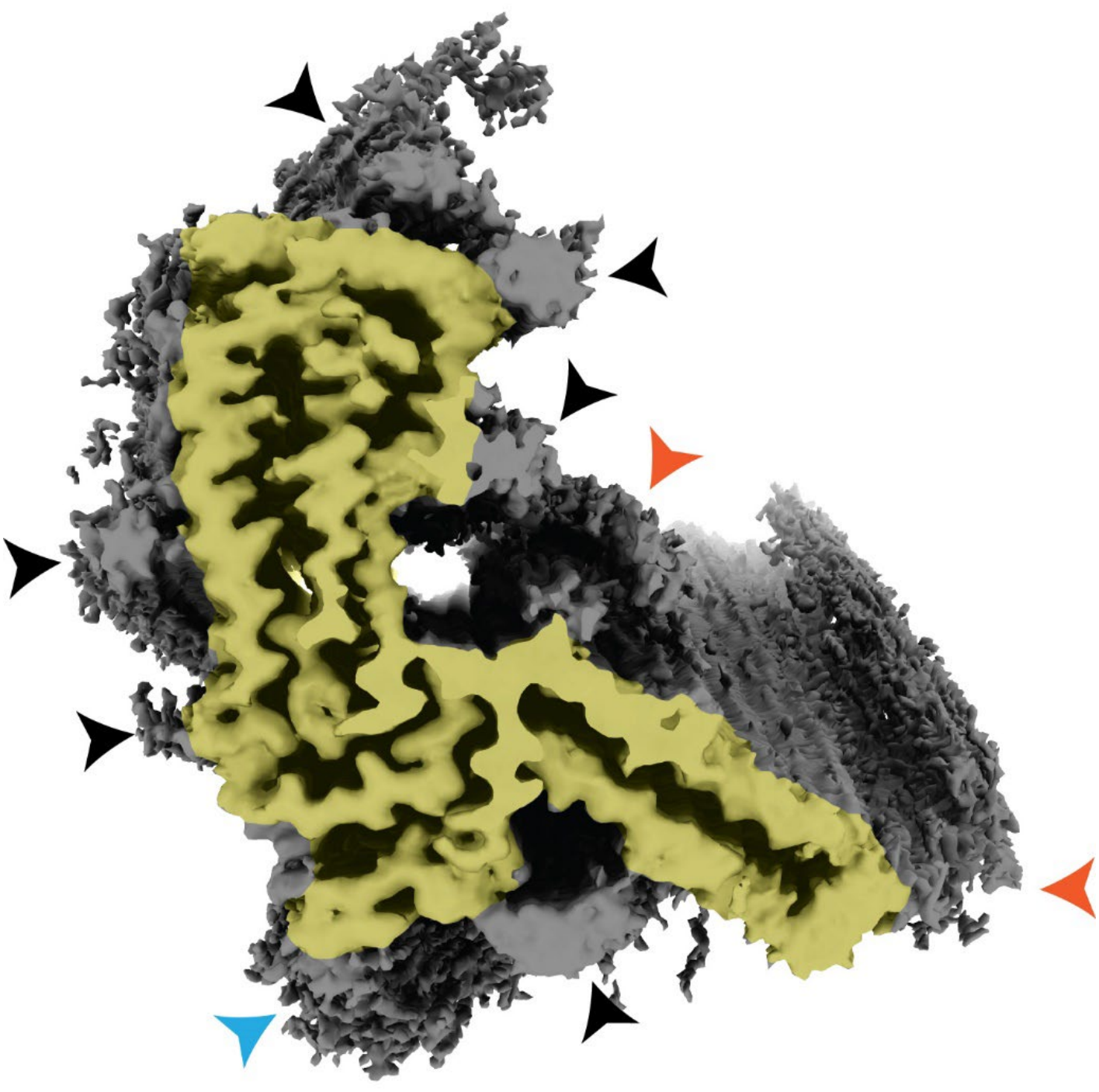
Sheep scrapie density map without post-processing. Density map from an earlier iteration of 3D auto-refinement without post-processing. Sheep scrapie PrP^Sc^ is highlighted in yellow and arrows are pointing to the peripheral densities. Red arrowheads: N-linked glycosylation at residues N184 and N200. Blue arrowhead: Density related to a probable GPI anchor. Black arrowheads: Unidentified densities at lysine cluster (K104, K107, K109 and K113) and at R159, R1167 and R223.

**Fig. S5:**
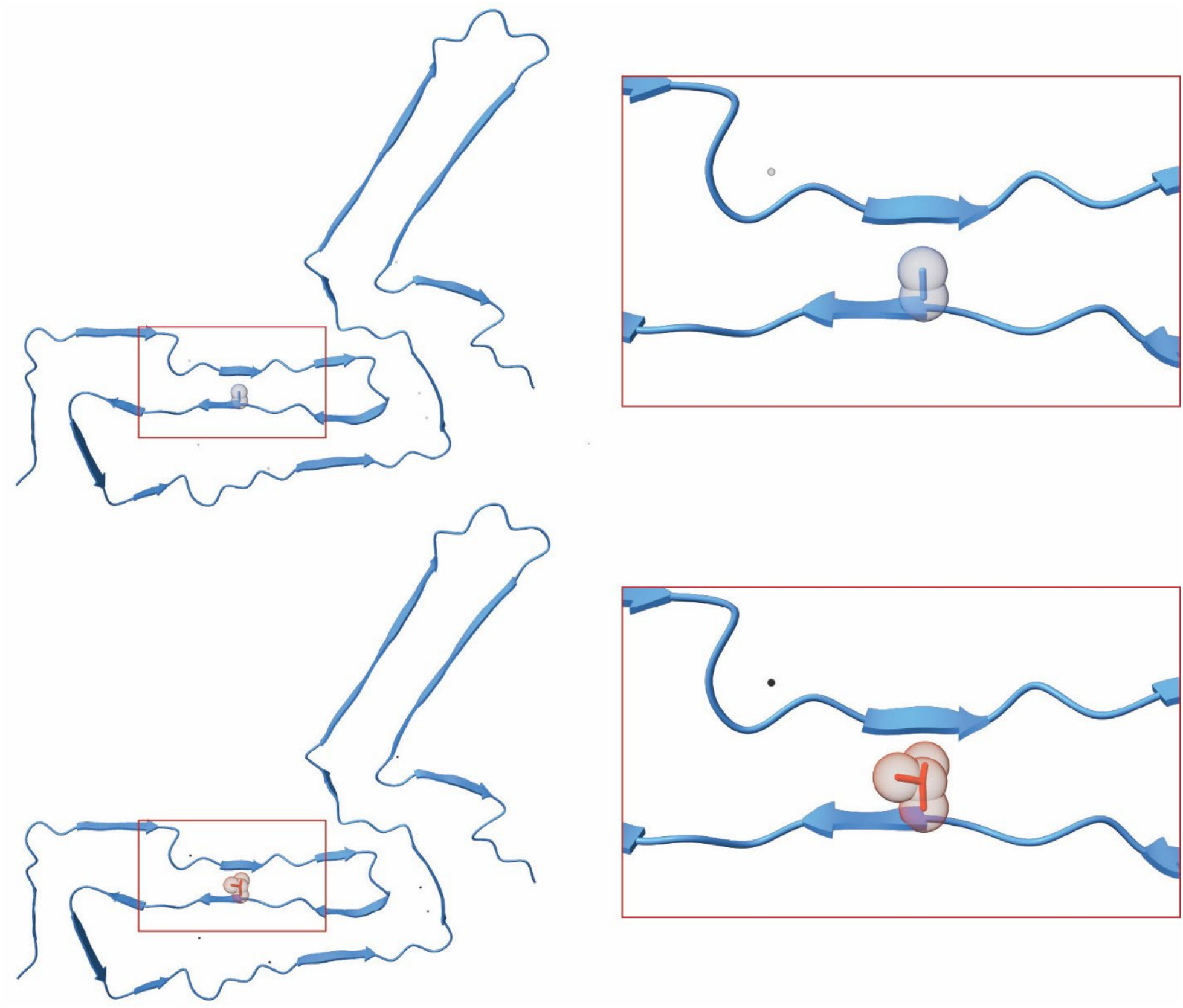
Cartoon of the A136V mutation. The upper row shows alanine (blue) and the lower row depicts valine (illustration of one of many possible rotamers, red) at position 136. The red inset shows a closer view of the position. Black dots are water molecules.

**Fig. S6:**
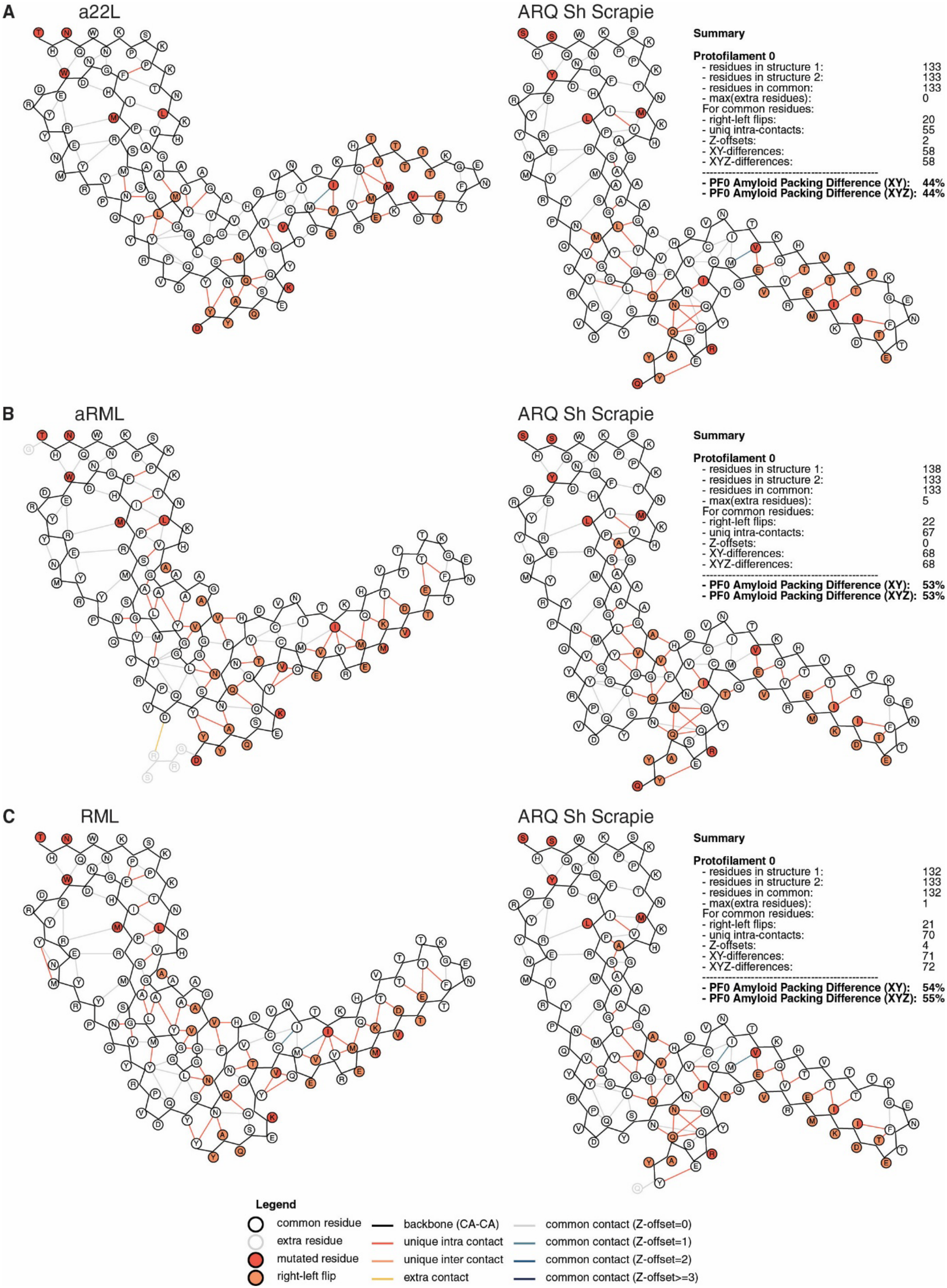
Amyloid Packing Difference (APD) comparison of ARQ sheep scrapie to mouse derived strains. (**A**) a22L vs. ARQ sheep scrapie. (**B**) aRML vs. ARQ sheep scrapie. (**C**) RML vs. ARQ sheep scrapie. The APD of ME7 vs. ARQ sheep scrapie is in the main text, Fig. 3A.

**Fig. S7:**
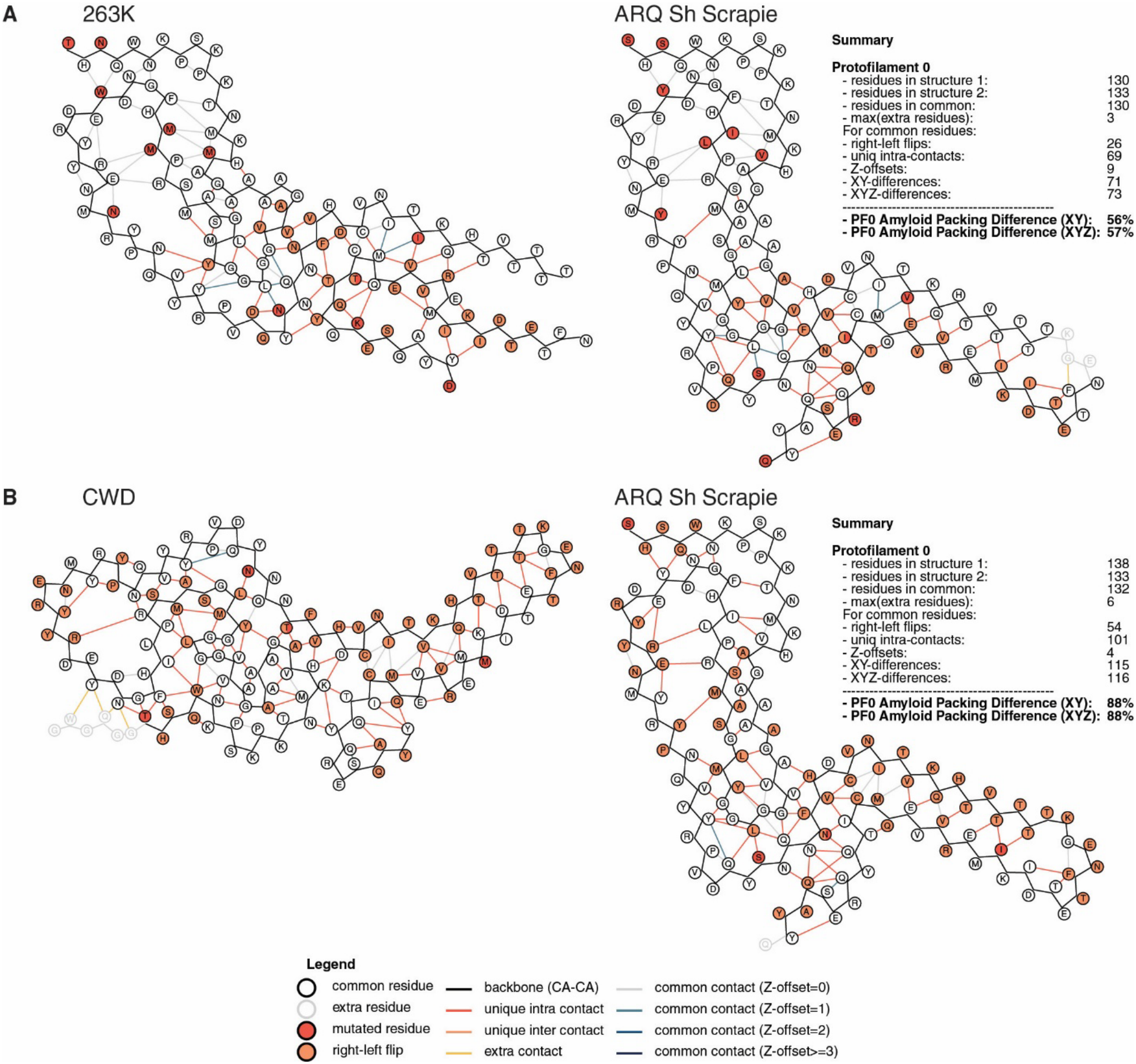
Amyloid Packing Difference comparison of ARQ sheep scrapie to 263K (A) and CWD (B).

**Table S1:**
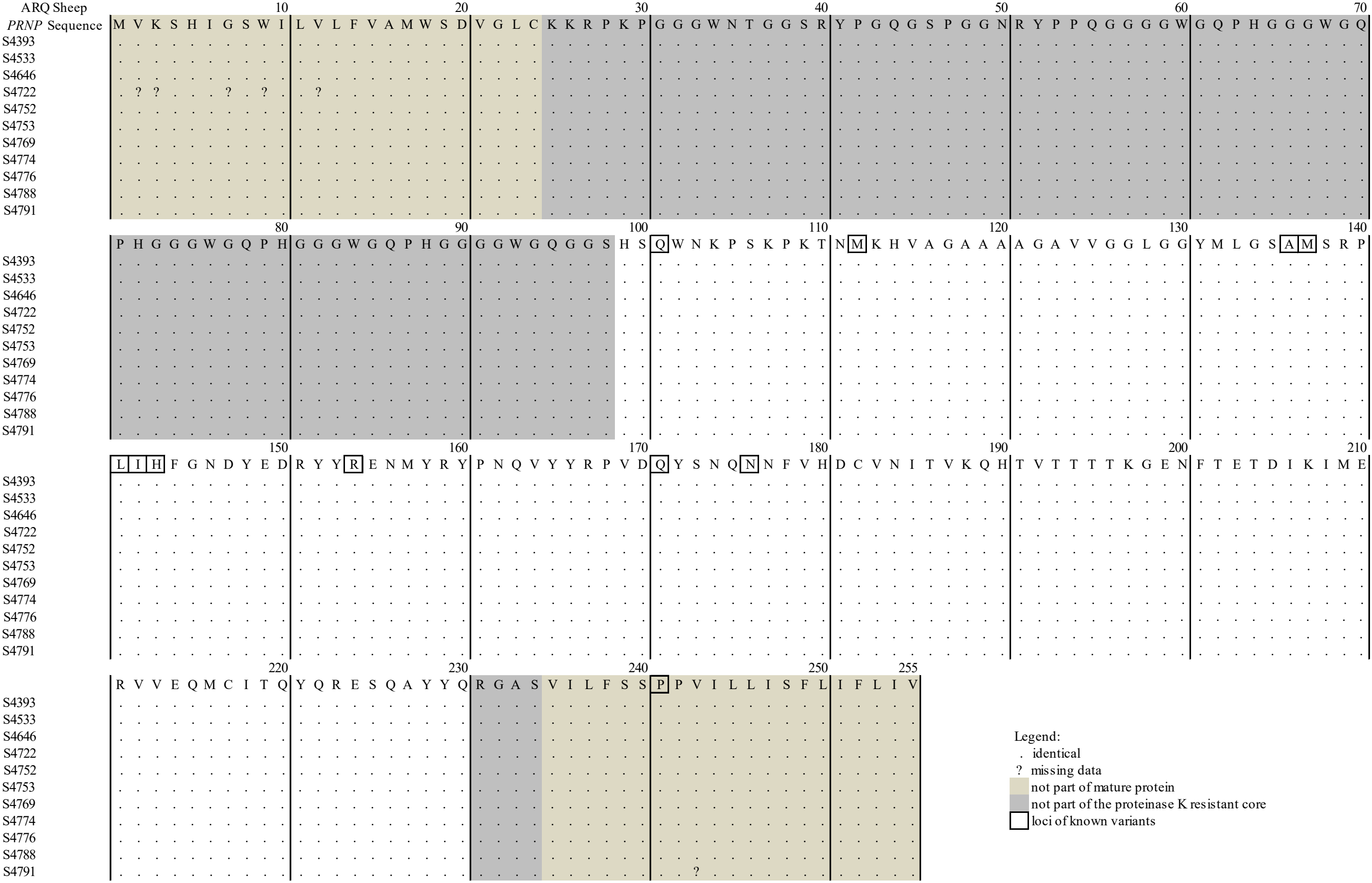
Study sheep *PRNP* genotyping: Sequences of the prion protein for the eleven sheep used for the ARQ PrP^Sc^ purification, aligned to the NM_001009481.1 sheep *PRNP* sequence. Dots indicate no variation in the translated amino acid sequences.

## Notes

### Competing Interest Statement

The authors have declared no competing interest.

